# Functional organization of social cognition and language in the human hippocampus

**DOI:** 10.64898/2026.12.17.774931

**Authors:** Ian Faul, Ben Deen

## Abstract

Beyond its established role in declarative memory, the hippocampus has been argued to contribute to a range of high-level cognitive domains including social cognition and language processing. However, the functional organization of hippocampal responses to high-level cognition in humans remains poorly understood. In association cortex, distinct large-scale networks support domains such as social and spatial cognition and language, but it remains unclear whether this organization is recapitulated in the hippocampus. Here, we addressed this question using precision fMRI in individual participants scanned extensively across a broad task battery. The hippocampus contained functionally distinct subregions responsive to places and people, as well as a language-responsive subregion which, unlike neocortical language regions, was not selective for linguistic content. Subregions were organized along the long axis, with place- and language-preferring subregions concentrated in the hippocampal head and person-preferring subregions in the body. Person- and place-preferring subregions were preferentially coupled with cortical networks of matching content preference. Together, these findings indicate that the social–spatial dissociation that organizes the default network extends into the hippocampus, whereas the language selectivity of neocortex does not. These results inform models of how the hippocampus interacts with association cortex to support high-level cognition.

## Introduction

The hippocampus has long been understood as essential to declarative memory and spatial navigation (O’Keefe & Nadel, 1978; Scoville & Milner, 1957; Squire & Zola-Morgan, 1991). It plays a critical role in binding together separate pieces of information—such as objects or concepts—into integrated relational representations that can be used for flexible inference in novel situations (Cohen & Eichenbaum, 1993). Recent work has highlighted a role for the hippocampus in a range of cognitive domains beyond long-term memory that rely on relational binding as a computation (Shohamy & Turk-Browne, 2013), including decision-making (Attaallah et al., 2024; Bakkour et al., 2019; Enkavi et al., 2017), language (Duff & Brown-Schmidt, 2012), discourse comprehension (Milivojevic et al., 2016; Reagh & Ranganath, 2023), and social cognition (Rubin et al., 2014; Schafer & Schiller, 2018). Using language and social cognition as case studies, the current study examines the functional organization of responses to high-level cognitive tasks in the hippocampus, and its relation to the network organization of association cortex.

Social cognition, the set of processes by which we understand other people and their actions, relies heavily on relational knowledge structures. To understand the causal basis of others’ behavior, we use a theory of mind (ToM)—a relational model linking mental states and actions (Baker et al., 2017). To understand social interactions, we use knowledge of relationships between multiple agents (Gershman & Cikara, 2020). While patients with hippocampal lesions don’t show dramatic impairments in social cognition (Duff et al., 2006; Klein et al., 1996; Rosenbaum et al., 2007), recent work has documented more subtle effects, including deficits in social communication (Duff et al., 2008; Duff et al., 2009) and reduced social network size (Davidson et al., 2012). Furthermore, the hippocampus has been argued to represent abstract cognitive maps that capture relations not just in physical space, but also social relationships (Mahmoodi et al., 2024; Park et al., 2021; Tavares et al., 2015; Teoh et al., 2026).

Similarly, recent work has revealed hippocampal contributions to language processing, which relies on relational binding across multiple levels from morphemes to discourse. While hippocampal lesions don’t lead to aphasia, they can cause subtle deficits in real-time language processing in cases that demand flexible interpretation (Duff & Brown-Schmidt, 2012). For instance, hippocampal amnesics show impaired comprehension of ambiguous referents (Kurczek et al., 2013), and diminished use of definite references (e.g., “the man” as opposed to “a man”) that rely on common ground between conversation partners (Duff et al., 2011). Furthermore, intracranial recordings have demonstrated that neural populations in the hippocampus contain information about semantic concepts (Dijksterhuis et al., 2024; Franch et al., 2026; Katlowitz et al., 2026; see also Piai et al., 2016).

A role for the hippocampus in social cognition and language raises the question: how are these cognitive domains functionally organized in this region? Does the hippocampus contain particular subregions that contribute to distinct domains, and if so, how are they anatomically organized? Furthermore, how do these subregions interact with neocortex to support social cognition and language? In association cortex, high-level cognitive processes rely on large-scale networks specialized for particular functions (Du et al., 2024). A substantial literature has demonstrated that social cognitive tasks elicit responses within the default network (DN), a distributed set of regions across the frontal, parietal, and temporal lobes (Contreras et al., 2012; Dodell-Feder et al., 2011; Saxe & Kanwisher, 2003). Recent work using precision fMRI to study the detailed organization of functional networks within individual brains has found that the DN in fact comprises two distinct, interdigitated networks, termed DN-A and B (Braga & Buckner, 2017). These networks are functionally dissociable: DN-A responds to tasks involving spatial cognition, such as mentally constructing a scene, while DN-B responds to tasks involving social cognition, such as ToM or person judgment (Deen & Freiwald, 2025; DiNicola et al., 2023; DiNicola et al., 2020; Silson et al., 2019). Language comprehension tasks elicit responses in a separate association network, the language network (LN), that is spatially adjacent to but distinct from the DN (Braga et al., 2020; Fedorenko et al., 2011; Paunov et al., 2019).

Is the domain-specific functional architecture of the DN and LN mirrored in the hippocampus? Or alternatively, are these cortical network dissociations collapsed into a domain-general architecture? Unique anatomical features of the hippocampus suggest that it may have weaker functional specialization than neocortex. The anatomy of the hippocampus can be understood in terms of two orthogonal axes along its folded sheet: the long axis, running anterior to posterior in the primate brain, and the transverse axis, which separates subfields including CA1-3 and the dentate gyrus (DG). CA3 pyramidal neurons are densely interconnected, with extensive dendritic arbors and recurrent collateral axons that span large stretches of the long axis (Ishizuka et al., 1995; Ishizuka et al., 1990). The hippocampus receives converging input from across association cortex, and theoretical models argue that the structure integrates this diverse information into relational representations (Davachi, 2006; Ranganath & Ritchey, 2012).

Other findings highlight functional heterogeneity within the hippocampus. Evidence from animal models shows that patterns of anatomical connectivity and gene expression vary along the hippocampal long axis (Strange et al., 2014). In humans, recent precision fMRI work has revealed that the anterior hippocampus is predominantly functionally connected to DN-A, while the posterior hippocampus is predominantly functionally connected to the parietal memory network (Angeli et al., 2025; Zheng et al., 2021). Furthermore, studies of functional responses in the human hippocampus to visual and mnemonic tasks have revealed content-specific activity, showing stronger responses to scenes versus objects in the middle-to-anterior hippocampus (Dalton et al., 2018; Gardette et al., 2022; Hodgetts et al., 2017; Read et al., 2024; Ross et al., 2018).

Despite evidence for functional heterogeneity, the existence and organization of responses to social cognition and language tasks in the hippocampus remains poorly understood. Rodent work has argued for a critical role of subfields CA1 and CA2 in social memory— remembering the identity of a conspecific (Hitti & Siegelbaum, 2014; Okuyama et al., 2016)— but it remains unclear whether this organizational feature is present in humans. One study using multivoxel pattern analysis found that semantic information about both people and places is represented in the hippocampus, but in different locations: middle hippocampus for people, and anterior for places (Morton et al., 2021). These results provide preliminary evidence that an organizing principle of association cortex—distinct regions supporting social and spatial cognition—may be reflected in hippocampal long axis organization.

Few studies have investigated hippocampal responses to language tasks. Recent work using a well-established localizer task implicated a subregion of the anterior hippocampus in sentence-level language processing (Blank et al., 2016; Wolna et al., 2026). This work found preliminary evidence for language selectivity, showing that the subregion responded more strongly when reading sentences relative to nonword lists, but did not respond to cognitively demanding working memory tasks. Furthermore, an analysis of resting-state correlations showed that the language-responsive hippocampal region was more correlated with the LN relative to parts of cortex responsive to working memory tasks (Blank et al., 2016). However, it remains to be seen whether this region responds selectively during language processing among a broader range of task conditions, including tasks with long-term memory demands, and the extent to which it is uniquely functionally connected to the LN among other association networks.

Here, we investigated the functional organization of social cognition and language responses in the hippocampus using precision fMRI of individual participants scanned multiple times while performing a wide range of tasks. We employed tasks tailored for each participant, involving close, personally familiar people and places, in order to boost mnemonic processing expected to drive hippocampal responses. By employing a broad task battery, we were able to rigorously assess functional selectivity across a large number of conditions. Hippocampal subregions showed clear content sensitivity, including robust selectivity for places and people and a relatively weak preference for language. Functional subregions showed distinct anatomical distributions along the long axis and dissociable patterns of functional connectivity to association networks. Overall, the results suggest that the hippocampus is organized, at least in part, by content domain.

## Methods

### Participants

Ten adults (5 men and 5 women, ages 28–40) participated in the study and completed multiple fMRI sessions. All individuals were right-handed, native English speakers with normal or corrected-to-normal vision and no reported neurological or psychiatric conditions. The study procedures were approved by the Rockefeller University Institutional Review Board, and all participants provided written informed consent prior to enrollment. Separate analyses of this dataset focused on brain regions outside of the hippocampus have been reported elsewhere (Deen & Freiwald, 2025; Deen et al., 2024).

### Tasks

We administered a broad set of perceptual and cognitive tasks designed to probe responses to familiar people and places, as well as language processing. Each participant identified six highly personally familiar people and places, which were used across multiple tasks. The mnemonic task battery included (i) visual perception of familiar and unfamiliar faces and scenes, as well as generic objects; (ii) semantic judgments about people, places, and objects; and (iii) episodic simulation of events involving people, places, and objects. In addition to mnemonic tasks, we implemented established tasks involving language comprehension (sentences vs nonword lists, Fedorenko et al., 2011), ToM (reasoning about false beliefs vs false “photos” or physical representations, Dodell-Feder et al., 2011), and dynamic visual processing (videos of moving faces, scenes, and objects, Pitcher et al., 2011). Each of the three scanning sessions paired two tasks in the following order: visual and ToM, semantic and dynamic visual perception, and episodic and language. All stimulus presentation materials are available at https://osf.io/5yjgh/, and full details about each task can be found in Deen et al. (2024).

In the visual perception task, participants viewed naturalistic images of faces, objects, and scenes presented one at a time. For each subject, we collected 20 images for each of the six familiar faces and six familiar places. Familiar face photographs were provided by friends or family members and were not seen by the participant beforehand. Control images consisted of six unfamiliar faces and scenes matched to the familiar set on age, race, and gender for faces, and on broad semantic category for scenes (e.g., “street exterior,” “interior room”). Object stimuli comprised six physically varied items (banana, baseball, feather, rock, sponge, wrench). Face and object images were chosen to be free of scene structure (e.g. wall corners or a horizon), while scenes contained no people. No images contained text. Across all five stimulus categories, images were matched within each participant on mean luminance, RMS contrast, and saturation in CIE-Lch space. Participants performed a one-back task to maintain attention. Post-scan questionnaires confirmed perfect recognition of familiar faces (100%) and high recognition of familiar scenes (84%), with no false recognition of unfamiliar images.

In the semantic judgment task, participants rated attributes of familiar people and places, as well as generic objects, using a 0–4 scale. People were judged on personality traits (e.g., confidence, anger, intelligence), places on spatial and navigational properties (e.g., cramped, large, enclosed), and objects on physical characteristics (e.g., softness, heaviness, roughness). Each block contained four questions about a single identity and lasted 18 s, yielding 20 total judgments per condition and identity.

For the episodic simulation task, participants first listed common conversation topics for each familiar person and frequently visited subregions for each familiar place. During scanning, they were prompted to imagine new (not previously experienced) events involving these people, places, or objects—e.g., a familiar person discussing a chosen topic, moving through a familiar location, or an object interacting physically with its environment. Each imagination block lasted 18 s, preceded by a 3-s verbal cue and followed by a 1-s response prompt. After scanning, participants completed trial-wise ratings on difficulty, vividness, emotional response, and memory involvement for a subset of 2/5 trials, and provided written descriptions to verify successful recall of imagined content (9/10 participants described all scenarios; one was only able to recall 75%). All main tasks used palindromic block orders across five runs (8–13 minutes each), with 4-s fixation intervals between blocks and additional fixation periods at the start, middle, and end of the session to establish baseline estimates. Localizer tasks were administered in separate 4–5-minute runs (four runs each for ToM and language, six for dynamic perception).

### MRI Acquisition

Participants completed three 2.5-hour scanning sessions on a Siemens 3T Prisma MRI system. Acquisitions included task-based functional runs, approximately 40 minutes of high-resolution anatomical imaging, 60 minutes of resting-state data acquisition, and spin-echo scans for susceptibility distortion correction. Three T1-weighted and three T2-weighted anatomical images were collected at 0.8-mm isotropic resolution. Functional task and resting-state data were acquired using a multiband, multi-echo echo-planar imaging sequence optimized to enhance temporal signal-to-noise ratio (tSNR) within the anterior medial temporal lobes (TR = 2 s; TEs = 14.4, 33.9, 53.4, 72.9, 92.4 ms; voxel size = 2.4 × 2.4 × 2.5 mm; 48 oblique axial slices; multiband factor = 3; GRAPPA factor = 2; interleaved slice acquisition). Between every four task runs, we collected parameter-matched spin-echo images with AP and PA phase encode direction. Raw MRI data can be found at https://openneuro.org/datasets/ds003814.

### MRI preprocessing

Data preprocessing and analysis was conducted using a custom pipeline incorporating tools from FSL, FreeSurfer, AFNI, Connectome Workbench, tedana, and Multimodal Surface Matching (MSM). The pipeline implementation is available at https://github.com/bmdeen/fmriPermPipe/ and dataset-specific wrapper scripts are provided at https://github.com/SocialMemoryLab/hippConn.

Anatomical preprocessing followed an approach adapted from the Human Connectome Project (HCP) pipeline (Glasser et al., 2013). For both T1- and T2-weighted images, three acquisitions were linearly aligned using FSL’s FLIRT and averaged (Jenkinson et al., 2002). The resulting T2-weighted image was registered to the T1-weighted image, and the images were oriented to the anterior commissure–posterior commissure axis through rigid-body registration to MNI152NLin6Asym space. Bias-field correction was performed using the square root of the product of the T1- and T2-weighted images (Glasser & Van Essen, 2011). FreeSurfer’s recon-all was used to reconstruct cortical surfaces and generate subcortical parcellations (Dale et al., 1999). Individual cortical surfaces were subsequently aligned to the fsLR template using sulcal-based surface registration with MSM (MSMSulc, Robinson et al., 2014). The resulting registration was used to map the HCP multimodal cortical parcellation onto each participant’s cortical surface (Glasser et al., 2016).

Functional MRI data were processed using a pipeline designed to maximize temporal signal-to-noise ratio (tSNR) from multi-echo data while minimizing loss of spatial resolution. Head-motion parameters were initially estimated with MCFLIRT. Intensity spikes were then attenuated using AFNI’s 3dDespike, followed by slice-timing correction with FSL’s slicetimer. Motion correction, susceptibility-induced distortion correction using topup (Andersson et al., 2003), and rigid-body alignment to a functional template were combined into a single transformation to limit interpolation-related spatial blurring.

Multi-echo independent component analysis (ME-ICA) was conducted with tedana, with manual component-level adjustments, to identify and remove noise components not associated with blood-oxygen-level-dependent (BOLD) signal (Kundu et al., 2012). Subsequent analyses used data from which ICA-classified non-BOLD components had been removed. The cleaned data were optimally combined across echoes using voxelwise weights derived from locally estimated T2* values. The resulting images were intensity-normalized and resampled into participant-specific CIFTI space, aligned with the anatomical template, with cortical data represented at 32k-density fsLR surface resolution and subcortical data sampled at 2-mm volumetric resolution. Functional-to-anatomical alignment was established using boundary-based registration (bbregister, Greve & Fischl, 2009). Gaussian spatial smoothing with a 2-mm full-width at half-maximum (FWHM) kernel was applied separately to cortical surface and subcortical volumetric data.

For resting-state analyses, the global mean signal was regressed out to reduce residual global respiratory artifacts that remain after ME-ICA (Power et al., 2018). When analyses were run without global signal regression, there were no differences in the findings relevant to the present arguments. Finally, volumes associated with excessive interframe head motion were censored from subsequent analyses, using framewise displacement thresholds of 0.5 mm for task data and 0.25 mm for resting-state data.

### Whole-brain analysis

Individual-level whole-brain analyses were conducted within individual participants using AFNI’s 3dREMLfit, with temporal autocorrelation accounted for by fitting a coordinate-wise ARMA(1,1) model (Olszowy et al., 2019). Task-related regressors were modeled as boxcar functions convolved with a canonical double-gamma hemodynamic response function. Whole-brain results were subsequently used to define regions-of-interest.

### Region-Of-Interest (ROI) Analysis

ROI-based analyses were conducted to assess how functionally defined hippocampal subregions respond across a range of task conditions. ROIs were defined as the top N% of person- or place-preferring (semantic task) or language-preferring (language localizer) coordinates within the hippocampus. For main analyses, we used the value *N* = 5 for consistency with our prior work (Deen et al. 2024, Deen & Freiwald 2025), while supplementary analyses demonstrated consistent results across a range of ROI sizes from 5 – 40% (Fig. S1). The semantic task was used for ROI definition because this task is the least susceptible to potential confounds, such as differences in high-level visual features or imagined content. The hippocampus was defined using Freesurfer’s volumetric segmentation, manually inspected to confirm accuracy.

To assess functional connectivity between regions of the hippocampus and cortical networks, we additionally defined ROIs capturing person-preferring regions of DN-B, place-preferring regions of DN-A, and language-preferring regions of LN. Prior work has demonstrated that task-based ROIs defined with this protocol show close correspondence with functional networks defined by resting-state correlations (Braga et al., 2020; Deen & Freiwald, 2025). ROIs were defined as the top 5% of coordinates for a given contrast within anatomical search spaces comprised of combinations of regions from the Glasser’s multimodal parcellation (Glasser et al., 2016). For the DN, these included medial prefrontal cortex (MPFC), medial parietal cortex (MPC), temporoparietal junction (TPJ), superior frontal gyrus (SFG), anterior superior temporal sulcus (ASTS), parahippocampal cortex (TH), and temporal pole (TP). For the LN, these included anterior temporal cortex (AntTemp), posterior temporal cortex (PostTemp), inferior frontal gyrus (IFG), middle frontal gyrus (MFG), and temporo-parietal junction (TPJ). Details on which parcels comprised each search space are provided in Deen and Freiwald (2025).

To extract hippocampal task responses, a leave-one-run-out analysis was performed, in which ROIs were defined in all but one run of data, and responses extracted in the left out run. Statistics were performed on percent signal change values across runs, using a linear mixed effects model (MATLAB’s fitlme) with participant included as a random effect. Significance was assessed using a Bonferroni-corrected alpha value (alpha: 0.05/3 = 0.017), where 3 was the number of ROI-defining contrasts. For person- and language-preferring ROIs, responses to people were compared with places and objects, across visual, semantic, episodic, and dynamic tasks. Additionally, responses to familiar/unfamiliar faces were compared. For place-preferring ROIs, responses to places were compared with people and objects across tasks, and responses to familiar/unfamiliar scenes were compared. For all ROIs, we compared responses to false belief versus false photo and sentence versus nonword list conditions. All comparisons were paired and one-tailed.

### Spatial Organization Analysis

To quantify the spatial distribution of ROI voxels, we subdivided the hippocampus into segments along the long and transverse axes. The hippocampus was manually divided into head, body, and tail segments along the long axis using protocol from Pruessner et al. (2000). Hippocampal subfield segmentation was performed using the Automatic Segmentation of Hippocampal Subfields (ASHS) algorithm applied to high-resolution T2 images (Yushkevich et al., 2015). For each segment and ROI, we computed the number of ROI voxels within the segment as a proportion of the total size of the segment. To analyze differences in volumes across segments, we used a linear mixed model for each ROI and segmentation type (long or transverse axis). The model included fixed effects of segment and hemisphere, with participant included as a random intercept. Statistical significance of fixed effects was assessed using mixed-model ANOVA, with a Bonferroni-corrected alpha value (alpha = 0.017). Paired, two-tailed post-hoc t-tests were then conducted on the fitted model contrasts where a significant effect of segment was observed. Additionally, to visualize the overall distribution of ROI locations across participants, ROIs in each subject were registered to .5mm-resolution MNI space, and then averaged.

### Multivoxel Pattern Analysis

MVPA was performed using voxel-wise activity patterns from the hippocampus across runs within each participant. We trained linear support vector machine (SVM) classifiers to discriminate between 1) the sentence and nonword list conditions, 2) the people and places conditions of the semantic task, and 3) the people and places conditions, generalizing across visual, semantic, and episodic tasks. A linear classifier was chosen to maximize interpretability and reduce the risk of overfitting given the high dimensionality and limited number of observations. A leave-one-run-out (LORO) train/test split was used. Tuning of the regularization parameter C was conducted using nested LORO cross validation within each iteration, where the C value with the highest accuracy was selected for training the full SVM. A null distribution was generated by randomly shuffling condition labels 1,000 times within each participant and recomputing classification accuracy for each permutation. Observed classifier performance was compared against this null distribution to assess statistical significance. To account for potential hemispheric differences in representational structure, analyses were conducted independently within the left and right hippocampus, with accuracy then averaged across hemispheres.

### ROI-Based Functional Connectivity Analysis

Resting-state partial correlations were computed between language-, person-, and place-preferring regions defined in the hippocampus and the corresponding cortical networks (LN, DN-B, and DN-A). For each cortical network, time series were averaged across its constituent ROIs, and partial correlations were computed for each hippocampal ROI while controlling for the other two cortical networks. Analyses were performed in volumetric native functional space to preserve anatomical specificity. Fisher-z-transformed correlation values were analyzed using a linear mixed-effects (LME) model with participant as a random effect and hippocampal ROI, cortical network, and hemisphere as fixed effects. As above, significance was evaluated at a Bonferroni-corrected threshold of alpha = 0.017 (correcting for comparisons across 3 ROIs), with paired, two-tailed post-hoc tests conducted on fitted model contrasts. with paired, one-tailed post-hoc tests conducted on fitted model contrasts.

### Seed-based Whole-Brain Connectivity Analysis

To complement the ROI-based functional connectivity analysis, we computed whole-brain functional connectivity maps using each of the six hippocampal ROIs as seeds. As above, the analysis was performed in native functional space, with correlation maps subsequently resampled to the cortical surface for visualization. Time series preprocessed with and without global signal regression were employed, though results were largely similar for both.

## Results

The current work examines the functional organization of responses to language and social cognition in the human hippocampus. We used precision fMRI in participants scanned repeatedly across a diverse battery of tasks, including visual, semantic, and episodic tasks involving familiar people and places and generic objects, as well as established tasks probing language, ToM, and dynamic visual perception. Optimized multi-echo data acquisition resulted in high tSNR within the hippocampus (mean = 99). We examined the response profile, spatial organization, and resting-state correlation patterns of three hippocampal functional ROIs: language-preferring, person-preferring, and place-preferring.

As an initial step, we verified that each ROI captured distinct hippocampal subregions. Person-preferring and place-preferring regions were non-overlapping by definition, as they were defined using inverse contrasts. Spatial overlap between the remaining pairs of ROIs was low, as measured by the Dice coefficient (language- and person-preferring: 0.04; language- and place-preferring: 0.11). This confirms that the subsequent results describe three distinct functional subregions of the hippocampus.

To what extent are hippocampal subregions selective for social, spatial, and linguistic processing across tasks? To avoid non-independence errors, we defined ROIs and extracted responses using separate subsets of data (Fig. 1, Table S1). We identified a significant preference for sentences over nonwords in the left hemisphere (*t*(39) = 3.77, *P* < 0.001), but not the right (*t*(39) = 1.58, *P* = 0.061). However, in both hemispheres, the magnitude of response to the language condition was quantitatively lower than numerous other conditions, across visual, semantic, and episodic tasks. Across both hemispheres and all three mnemonic tasks, the language-preferring ROI responded significantly more to social versus object conditions (*P*’s < 0.017), as well as spatial vs object conditions (*P*’s < 0.017). Together, these results suggest that the hippocampus does contain a functional subregion responsive to sentences over nonword lists, consistent with prior work (Blank et al., 2016; Wolna et al., 2026), but that this response is not selective across a broad range of task conditions.

**Figure 1.**
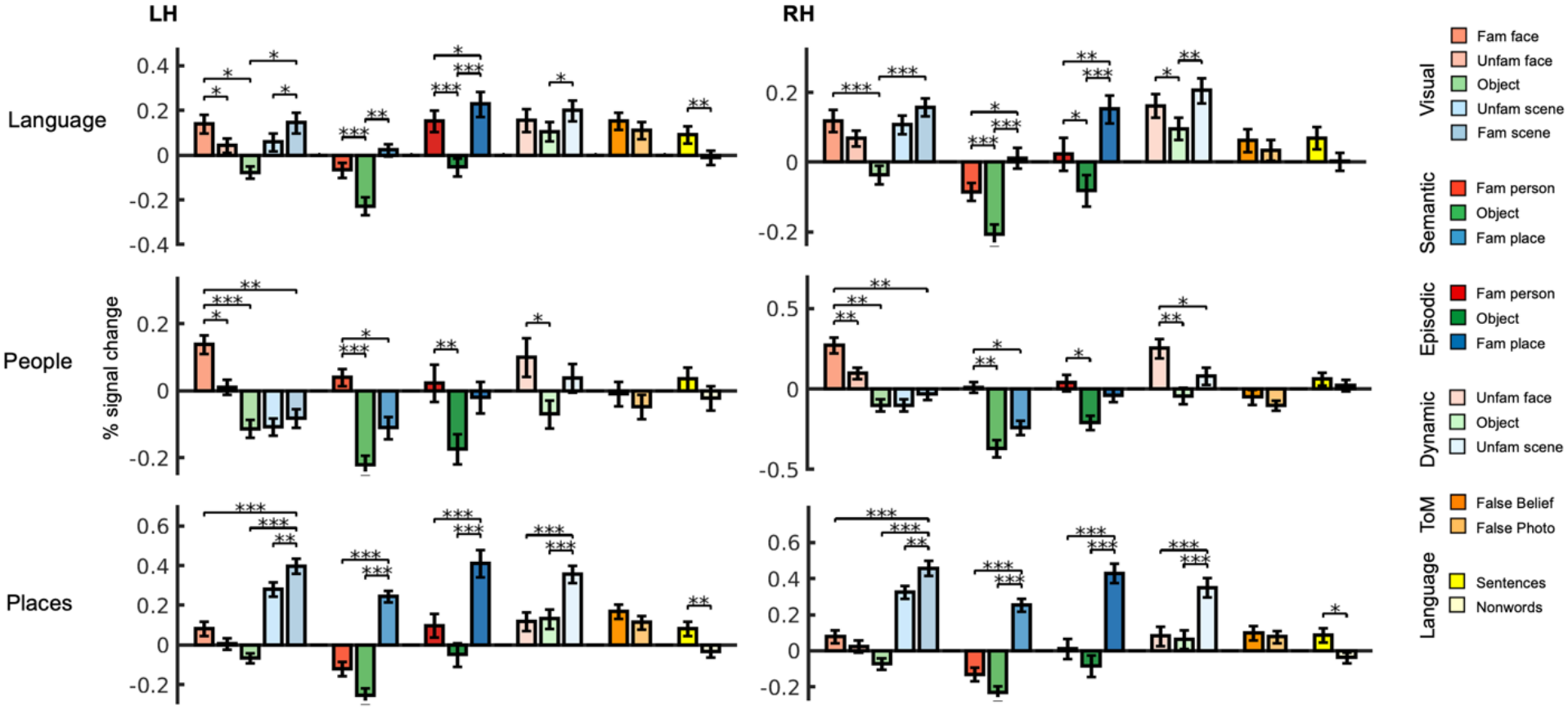
Hippocampal subregions show distinct patterns of content selectivity. Functional regions-of-interest (ROIs) were defined as the top 5% of person-, place-, or language-preferring coordinates within the hippocampus. Responses (% signal change) were extracted from independent data. Error bars show standard error across runs. * *P* < 0.05/3 = 0.017, ** *P* < 10^-3^, *** *P* < 10^-4^ (linear mixed effects model, with participant included as random intercept).

The person-preferring ROI, by contrast, showed a stronger pattern of selectivity for social information. This region responded significantly more to person versus place conditions in the visual (LH: *t*(49) = 3.58, *P* < 0.001; RH: *t*(49) = 3.64, *P* < 0.001) and semantic tasks (LH: *t*(49) = 2.97, *P* < 0.01; RH: *t*(49) = 3.25, *P* < 0.01), but did not in the episodic task (LH: *t*(49) = 1.65, *P* = 0.053; RH: *t*(49) = 1.12, *P* = 0.13). There was a significant person over place response to dynamic visual task in the right hemisphere, but not the left (LH: *t*(59) = 1.70, *P* = 0.047; RH: *t*(59) = 2.40, *P* < 0.01). The person-preferring ROI also responded significantly more to person versus object conditions in the visual, semantic, episodic, and dynamic visual tasks (all *P*’s < 0.01). In the visual task, there was a significantly greater response to images of familiar vs unfamiliar faces (LH: *t*(49) = 2.95, *P* < 0.01; RH: *t*(49) = 3.52, *P* < 0.001). This region did not respond more strongly to the false belief versus false photo condition in the ToM localizer (LH: *t*(39) = 0.87, *P* = 0.19; RH: *t*(39) = 0.86, *P* = 0.20). Together, this suggests moderate selectivity for the social content domain within the hippocampus, with clearer effects observed for tasks involving a long-term memory component. This can be contrasted with previously reported responses in DN-B in the same dataset, which were strongly selective for social information irrespective of mnemonic content (Deen & Freiwald, 2025).

The greatest response magnitudes and selectivity were observed within the place-preferring ROI. This hippocampal subregion showed a significantly greater response to places than people and objects across visual, semantic, episodic, and dynamic visual tasks (all *P*’s < 10^-4^), as well as a significantly greater response to images of familiar over unfamiliar places (LH: *t*(49) = 3.90, *P* < 0.001; RH: *t*(49) = 3.63, *P* < 0.001). Unexpectedly, the place-preferring ROI also responded more strongly bilaterally to sentences versus nonwords in the language task (LH: *t*(39) = 3.79, *P* < 0.001; RH: *t*(39) = 2.91, *P* < 0.01). Overall, these results demonstrate that the hippocampus contains subregions with distinct patterns of content selectivity, with differences in the strength of selectivity for different types of content: strongest for places, intermediate for people, and weakest for language.

How are content-sensitive functional subregions spatially distributed across the hippocampus? We next investigated how functional ROIs were distributed along the long and transverse axes. To assess long axis organization, we subdivided the hippocampus into three segments (head, body, and tail) and measured the proportion of each segment’s volume comprised of ROI voxels. The place-preferring ROI was predominantly located in the hippocampal head (Fig. 2). A two-way ANOVA showed a main effect of segment (*F*(2, 54) = 23.14, *P* < 0.001) with neither an effect of hemisphere (*F*(1,54) = 0.068, *P* = 0.80) nor a segment-by-hemisphere interaction (*F*(2, 54) = 0.80, *P* = 0.45). Post-hoc pairwise *t*-tests confirmed a larger proportion of place-preferring voxels in the head compared to the body (*t*(54) = 6.47, *P* < 10^-4^) and tail (*t*(54) = 5.05, *P* < 10^-4^), with no difference between the body and tail (*t*(54) =-1.42, *P* = 0.16).

**Figure 2.**
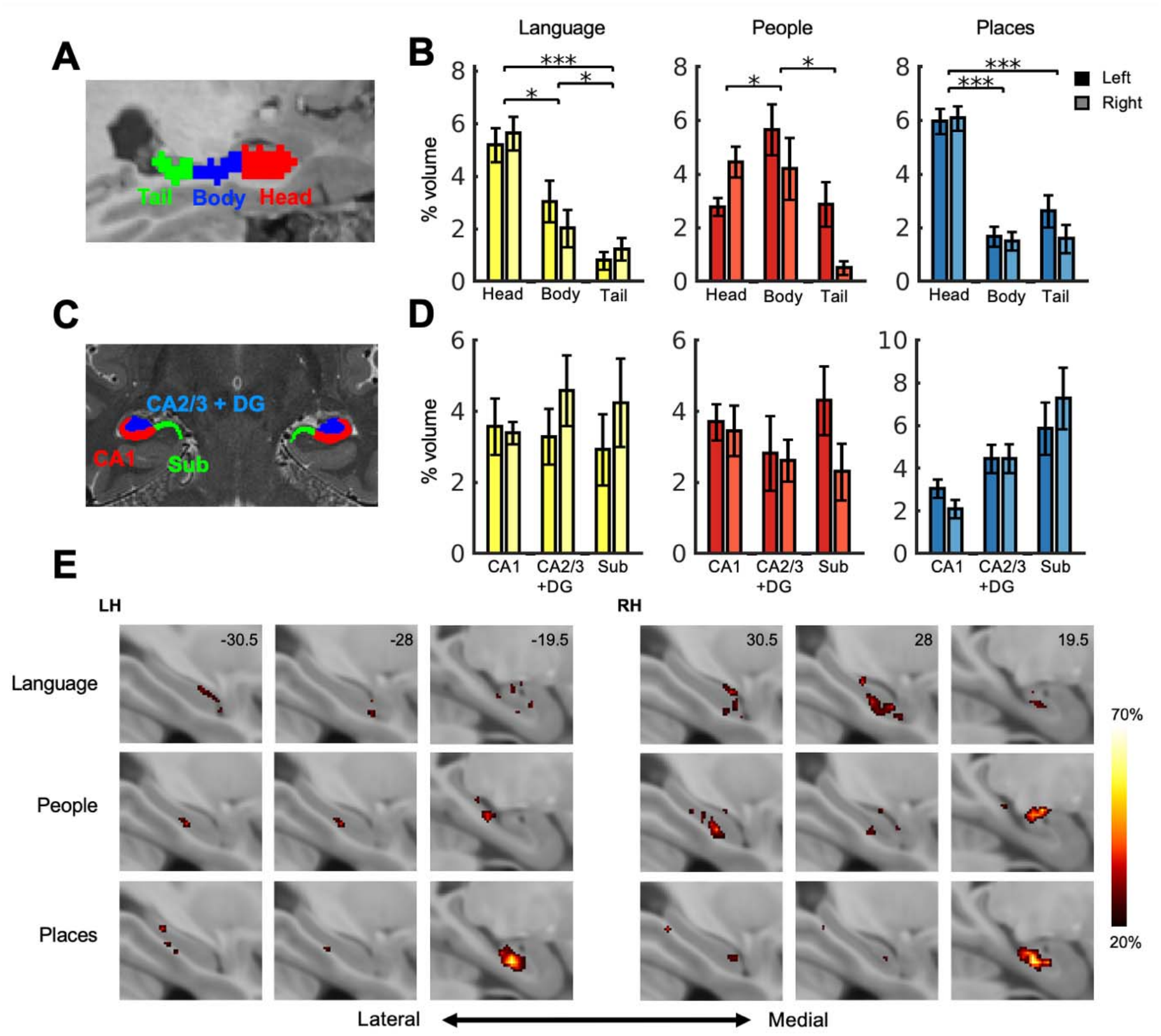
Distinct spatial organization of person, place, and language responses in the hippocampus. A) Left: example of head/body/tail segmentation in an individual participant. Right: The distribution of ROI voxel locations within head, body, and tail regions, expressed as a % of each region’s volume. * P < 0.05/3 = 0.017, ** P < 10^-3^, *** P < 10^-4^ (linear mixed effects model, with participant included as random intercept). B) Heat maps of ROI location across

The language ROI also showed a significant effect of segment (*F*(2,54) = 12.87, *P* < 10^-4^) with neither an effect of hemisphere (*F*(1,54) = 1.38, *P* = 0.25) nor a segment-by-hemisphere interaction (*F*(2,54) = 0.94, *P* = 0.40). Post-hoc pairwise *t*-tests confirmed a larger proportion of language-preferring voxels in the head compared to the body (*t*(54) = 2.48, *P* = 0.016) and the tail (*t*(54) = 5.07, *P* < 10^-4^), and body compared to tail (*t*(54) = 2.59, *P* = 0.012). The person-preferring ROI likewise showed a significant effect of segment (*F*(2, 54) = 4.68, *P* = 0.013), with no hemisphere (*F*(1, 54) = 1.85, *P* = 0.18) or interaction (*F*(2, 54) = 3.92, *P* = 0.026) effects after Bonferroni correction. Post-hoc pairwise *t*-tests confirmed a larger proportion of person-preferring voxels in the body compared to both the head (*t*(54) = 2.69, *P* < 0.01) and tail (*t*(54) = 2.61, *P* = 0.011), with no significant difference between the head and tail (*t*(54) = –0.08, *P* = 0.93).

How are these functional subregions distributed across hippocampal subfields? To assess transverse axis organization, we used high-resolution T2-weighted anatomical images to subdivide the hippocampus into CA1, CA2/3/DG, and the subiculum. Across all three functional ROIs, no significant effects of subfield or hemisphere, nor subfield-by-hemisphere interactions, were observed after multiple comparison correction (all *P*’s > 0.05/3). However, given the limited spatial resolution of these data (2.5mm), these results don’t provide strong evidence against subfield organization.

While the ROI-based analysis focuses on maximally content-sensitive subregions, we next sought to evaluate differences in spatial patterns of response to social, spatial, and language task conditions across the whole hippocampus. To this end, we used MVPA to ask whether these conditions evoked reliably distinct patterns of activity. We trained a linear support vector machine (SVM) to discriminate between sentence and nonword conditions of the language task, between person and place conditions of the semantic task, and between person and place conditions generalizing across visual, semantic, and episodic tasks (Fig. 3). Classification was performed separately within each subject and hemisphere using voxel-wise activity patterns extracted from hippocampus.

**Figure 3.**
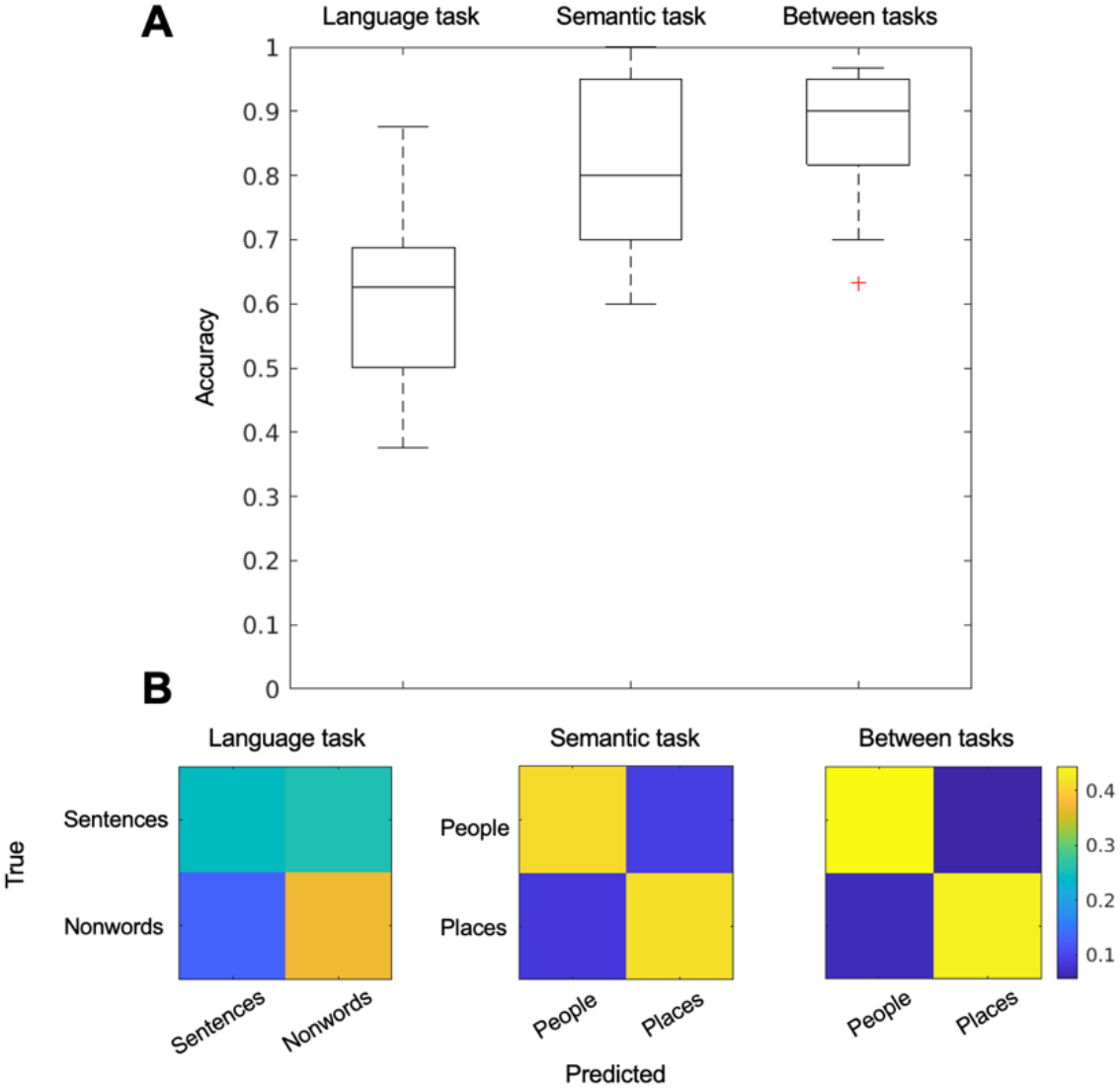
Patterns of hippocampal response discriminate sentences versus nonwords and people versus places. A) Classification accuracy (linear support vector machine) for 1) sentences versus nonwords; 2) people versus places (semantic task); and 3) people versus places (generalizing across visual, semantic, and episodic tasks). B) Confusion matrices for each classifier.

For the semantic task, the classifier was able to reliably decode person and place conditions (accuracy = 0.83, *P* = 0.013). This remained the case when requiring generalization across tasks (accuracy = 0.87, *P* < 0.001). These results indicate that social and spatial information processing elicit distinct patterns of response across the hippocampus.

Generalization of decoding across three tasks with very different perceptual input and cognitive demands suggests that this effect is driven by content domain (people versus places) and is not driven by a confound specific to any one of the tasks. For the language task, classification was significantly above chance (accuracy = 0.61, *P* = 0.03), albeit lower than the other two conditions. The confusion matrix (Fig. 3b) suggested that meaningful sentences runs were more frequently misclassified as nonword lists than vice versa.

We next asked whether different parts of the hippocampus preferentially interact with parts of cortex with similar response profiles. We assessed resting-state functional connectivity between hippocampal functional ROIs and person-, place-, and language-preferring networks within association cortex (Fig. 4). Prior work demonstrates that cortical regions defined with these exact task contrasts correspond closely to networks DN-B (person-preferring), DN-A (place-preferring), and LN (language-preferring) (Braga et al., 2020; Deen & Freiwald, 2025). We observed a main effect of cortical network (*F*(2, 162) = 5.24, *P* < 0.01), but not hippocampal ROI (*F*(2, 162) = 1.35, *P* = 0.26) or hemisphere (*F*(1, 162) = 0.03, *P* = 0.86). Critically, we observed a significant interaction between hippocampal ROI and cortical network (*F*(4, 162) = 4.68, *P* < 0.01), demonstrating that distinct functional subregions of the hippocampus have different patterns of functional connectivity with association cortex.

**Figure 4.**
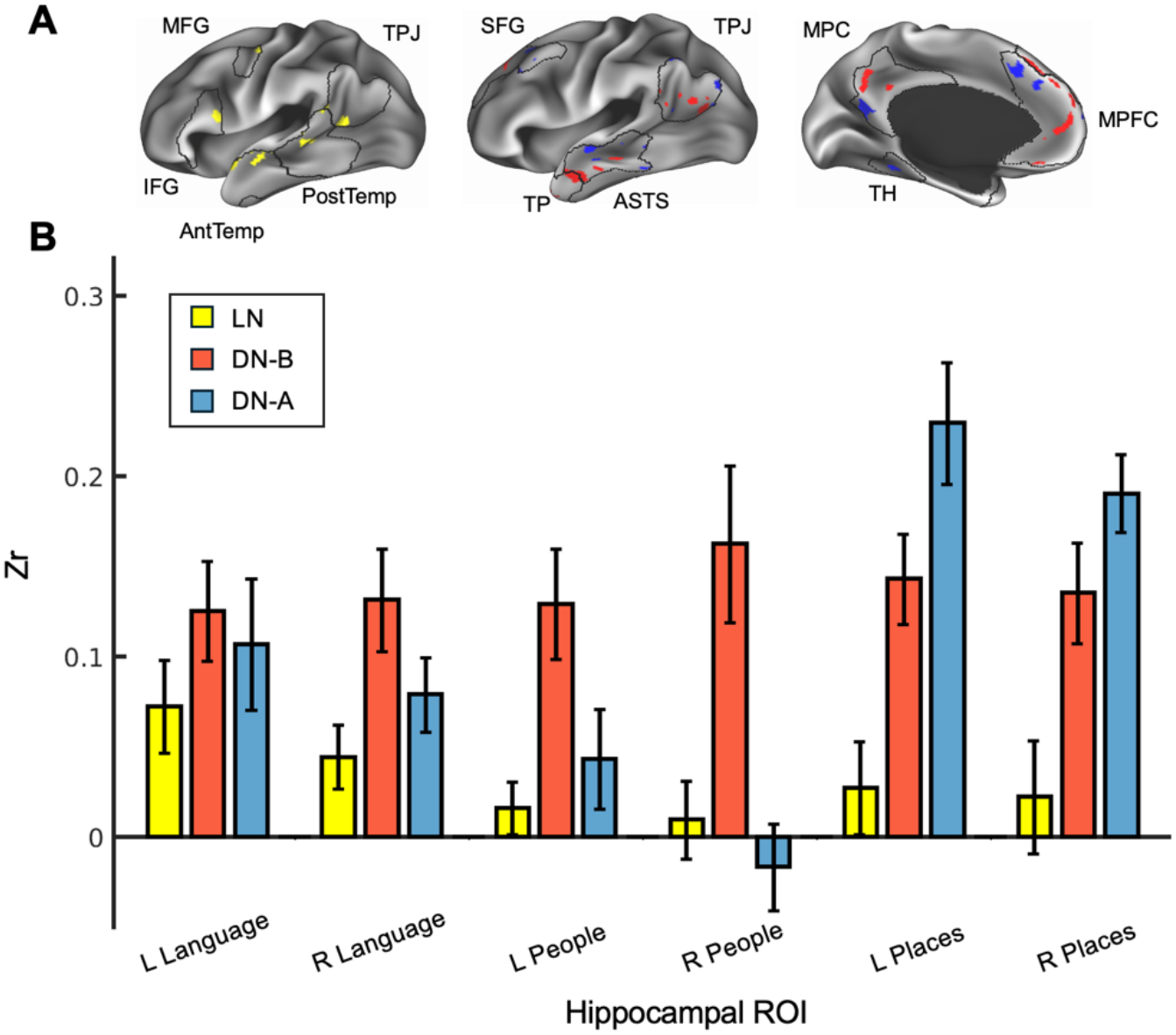
Language-, person-, and place-preferring hippocampal ROIs have divergent patterns of resting-state functional connectivity with cortical networks. A) Cortical network ROIs sample participant. Black outlines show anatomical search spaces, while colored regions show individually-defined functional ROIs. B) Partial correlations (z-transformed) between hippocampal ROIs and cortical networks, controlling for signal from the other cortical networks. Error bars show standard error across runs. Abbreviations: SFG, superior frontal gyrus; IFG, inferior frontal gyrus; AntTemp, anterior temporal lobe; PostTemp, posterior temporal lobe; TPJ, temporo-parietal junction; TP, temporal pole; ASTS, anterior superior temporal sulcus; MPC, medial parietal cortex; TH, parahippocampal cortex; MPFC, medial prefrontal cortex.

To further investigate the interaction between hippocampal ROI and cortical network, we conducted post-hoc *t*-tests (full statistical results in Table S2). The person- and place-preferring ROIs each showed strongest functional connectivity to the cortical network with matching content preferences. The person-preferring ROI showed stronger correlations with DN-B relative to LN (*t*(162) = 3.10, *P* < 0.005), and a trend toward stronger correlations with DN-B relative to DN-A, which did not reach significance after multiple comparison correction (*t*(162) = 2.36, *P* = 0.02). The place-preferring ROI showed stronger correlations with DN-A (*t*(162) = 5.56, *P* < 10^-4^) and DN-B (*t*(162) = 3.19, *P* < 0.005) relative to LN and a trend toward stronger correlations with DN-A relative to DN-B, which did not reach significance after multiple comparison correction (*t*(162) = 2.37, *P* = 0.02). By contrast, the language-preferring ROI showed numerically highest correlations with DN-B, and did not show significant differences in correlation strength across the three networks (all *P*’s > 0.1).

To investigate corticohippocampal functional connectivity more broadly, we next performed seed-based analyses within individuals (Fig. 5, S2-3). Across all ROIs and participants, patterns of functional connectivity consistently resembled the DN. Differences across ROIs appeared modest. However, some participants showed a pattern more closely resembling DN-A for the place-preferring ROI, and DN-B for the person preferring ROI. For instance, the place-preferring ROI showed correlations with a more posterior region of lateral parietal cortex, and a more inferior region of medial parietal cortex, both features associated with DN-A (Braga & Buckner, 2017). Together with the prior analysis, these results suggest that person- and place-preferring hippocampal subregions preferentially interact with cortical networks sharing like content sensitivity.

**Figure 5.**
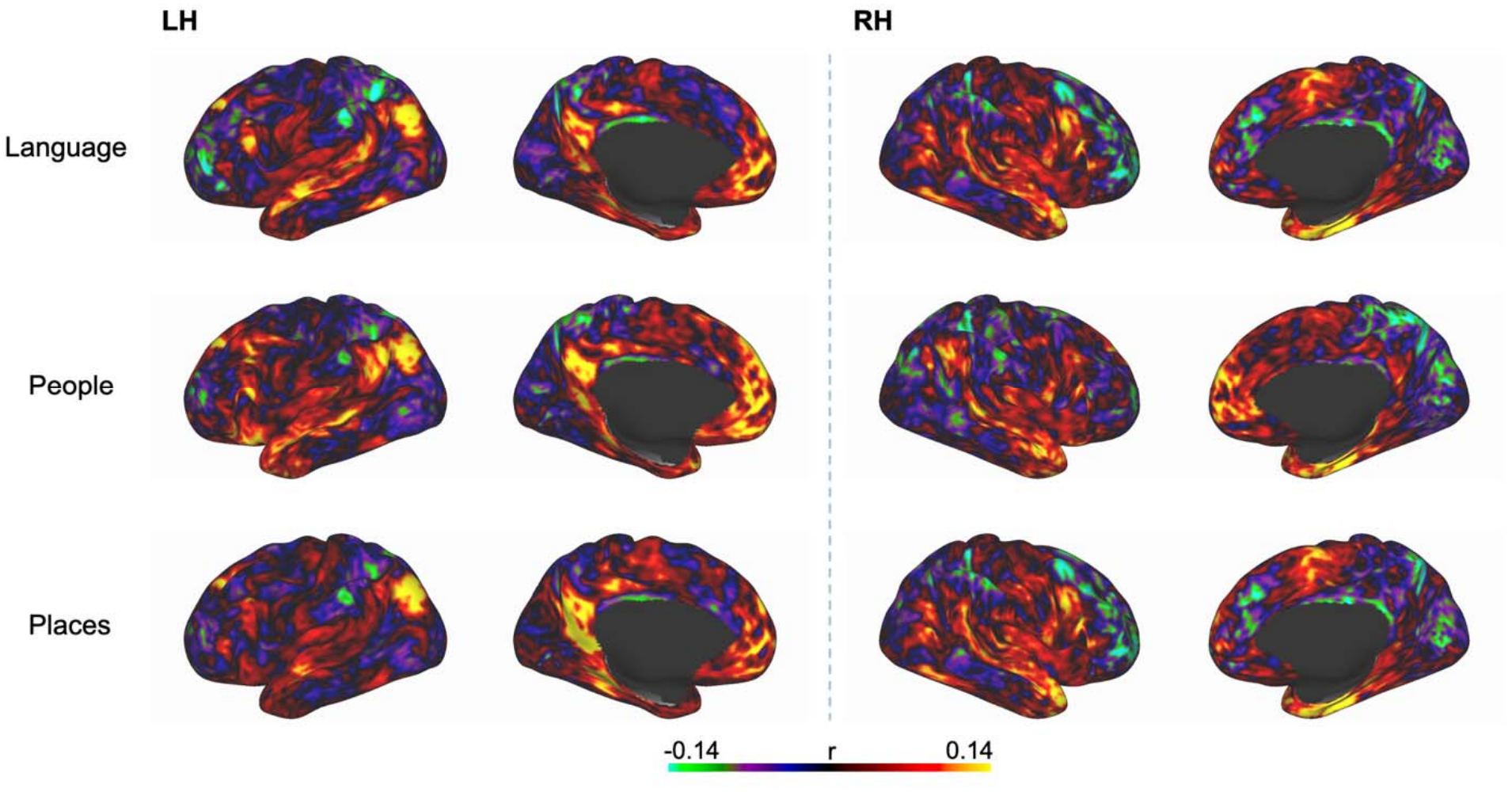
Cortical functional connectivity of hippocampal functional subregions. Seed-based resting-state correlation maps from a representative individual participant for language-, person-, and place-preferring ROIs.

## Discussion

Several lines of research have implicated the hippocampus in social cognition and language processing, but the functional organization of these processes within the structure has not been thoroughly characterized. In this study, we asked whether the functional organization of social cognition, spatial cognition, and language processing – previously well-characterized in neocortex – is recapitulated in the hippocampus. Specifically, we used a precision fMRI approach to examine the selectivity of hippocampal functional ROIs across a wide range of tasks, the anatomical distribution of these ROIs, and their connectivity to corresponding cortical systems. Our results indicate that the content-based dissociation between social and spatial cognition – previously observed within neocortical DN regions (Deen & Freiwald, 2025) – persists within the hippocampus. While there is a significant hippocampal language response, this response differs from neocortical language regions in its relatively weak selectivity across multiple conditions, and non-specific functional connectivity to the LN (Braga et al., 2020; Deen & Freiwald, 2025; DiNicola & Buckner, 2021; Du et al., 2024; Fedorenko et al., 2011). Anatomically, language-preferring and place-preferring ROIs were most commonly observed in the head of the hippocampus, while person-preferring ROIs were concentrated in the body. Together, these results suggest that the content-sensitive organization of cortical networks DN-A and B is preserved in the hippocampus, while language sensitivity is stronger in neocortex.

### The hippocampus is sensitive to, but not selective for, language processing

Previous studies of the hippocampus’ engagement in language processing using fMRI have reported language-selective activations relative to a working memory control task (Blank et al., 2016; Wolna et al., 2026). Here, employing the same language localizer as these previous studies, we replicate the result of a significant response to sentences over nonword lists in the left and predominantly anterior hippocampus. However, in comparing this response to a task battery known to engage the default network rather than the multiple demand network, we do not find the same pattern of functional selectivity as observed in neocortical language regions. Instead, the language-preferring ROI responded more strongly to tasks involving familiar people and places than to the sentence condition from the language task. This includes conditions from a visual task in which participants viewed images of familiar faces and scenes, with no text and no explicit need for language processing. These hippocampal subregions therefore cannot be described as “language-selective” like neocortical language areas. Their response to reading sentences versus nonword lists may instead reflect the engagement of a more general computation, such as binding multiple concepts. This explanation would be consistent with intracranial evidence for coding of semantic concepts in the hippocampus (Dijksterhuis et al., 2024; Franch et al., 2026; Katlowitz et al., 2026), and neurological evidence that hippocampal lesions don’t lead to aphasia but can lead to deficits in areas of linguistic processing that rely heavily on relational binding (Duff & Brown-Schmidt, 2012).

### Hippocampal responses to social and spatial cognition mirror DN dissociations

Across analyses, the most starkly dissociable functional profiles were observed for person- and place-preferring ROIs. The place-preferring ROI showed the largest univariate effects, reliable selectivity across the task battery, and a consistent anatomical location in the anteromedial hippocampus. The person-preferring ROI showed comparable domain selectivity, responding more strongly to people than places across tasks with the exception of episodic simulation. Using MVPA, we demonstrated that spatial patterns of hippocampal response to person and place conditions could be decoded with high (87%) accuracy even when requiring generalization across tasks. This provides strong evidence that this distinction reflects abstract content domain, rather than a confound unique to one specific task such as high-level visual properties associated with faces or scenes. These results suggest that a principle driving the organization of high-level association networks DN-A/B is recapitulated in the hippocampus (Deen & Freiwald, 2025). Consistent with this interpretation, functional connectivity between the hippocampus and DN was higher for regions with like domain preferences.

While person-preferring hippocampal ROIs showed responses to familiar people across multiple tasks, their response was not modulated by a ToM localizer task. This differs from the previously reported response profile of DN-B, which responds robustly to mental state reasoning tasks (Deen & Freiwald, 2025; DiNicola et al., 2020; Saxe & Kanwisher, 2003). These results indicate a potential functional dissociation between the contribution of hippocampal and neocortical systems to social cognition, in which the hippocampus is specifically involved in familiar person understanding but not ToM. This interpretation is consistent with the established role of the hippocampus in familiar person processing (Morton et al., 2021; Quiroga et al., 2005; Somerville et al., 2006; Trinkler et al., 2009), and the lack of deficits in ToM observed in medial temporal lobe amnesics (Rosenbaum et al., 2007).

### Spatial organization of hippocampal functional responses

The current results add to a substantial body of work demonstrating functional dissociations along the long axis of the hippocampus (Strange et al., 2014). Specifically, we found that place- and language-preferring responses are predominantly located in the hippocampal head, while person-preferring responses are more broadly distributed across the head and body. The localization of place-preferring ROIs is consistent with prior studies of scene knowledge, simulation, and perception, which have reliably found an anteromedial hippocampal response (Grady, 2020; Hassabis et al., 2007; Hoscheidt et al., 2010; Lee et al., 2013; Zeidman & Maguire, 2016). The result is also consistent with recent work demonstrating that among cortical networks, the anterior hippocampus is most strongly functionally connected with DN-A (Angeli et al., 2025; Reznik et al., 2024; Zheng et al., 2021).

A significantly greater proportion of the person-preferring ROI fell within the hippocampal body than the other two segments. These results are broadly consistent with prior work finding social responses in the anterior hippocampus (Grady, 2020), and encoding of conceptual information from the social domain in the middle hippocampus (Morton et al., 2021). While prior studies have demonstrated functional connectivity between DN-B and the anterior hippocampus (Angeli et al., 2025; Reznik et al., 2024), we extend these results by identifying a functional subregion within the hippocampus that is most strongly connected to DN-B.

Prior work suggests that content preferences may also be organized along the hippocampal transverse axis. In rodents, CA2 is essential for social memory (Hitti & Siegelbaum, 2014), and ventral CA1 stores memories of specific conspecifics (Okuyama et al., 2016). Object- and space-related entorhinal inputs project to distinct portions of CA1 and the subiculum (Witter et al., 2000). Scene responses have been localized to the subicular complex (Dalton et al., 2018; Hodgetts et al., 2017; Read et al., 2024). In the current data, the place-preferring ROI showed the numerically largest proportion of voxels in the subiculum, though differences across subfields did not reach significance. Neither the person- nor the language-preferring ROI showed a consistent subfield distribution. These null results should be interpreted cautiously. Our functional voxels (2.5mm) are coarse relative to subfield thickness and likely mix signal across neighboring subfields. Our segmentation also combined CA2 with CA3 and the dentate gyrus and was not able to test for social specialization in CA2 specifically. Ultra-high-field, submillimeter fMRI will be needed to determine whether subfield specialization accompanies the long-axis organization observed here.

## Conclusion

The present study provides converging evidence that the human hippocampus exhibits distinct functional organization across social and spatial content domains and linguistic processing, reflecting corresponding patterns in neocortex to varying degrees. These findings advance our understanding of how the hippocampus organizes high-level representations and how the structure is functionally situated with respect to high-level association cortex. They motivate future studies on the role of cortico-hippocampal interactions in learning representations of familiar people, and the precise computational role played by the hippocampus in language processing.

## Data/code availability

Stimulus presentation scripts can be found at https://osf.io/5yjgh/. Raw MRI data can be found at https://openneuro.org/datasets/ds003814. Data analysis scripts can be found at https://github.com/bmdeen/fmriPermPipe/ (pipeline) and https://github.com/SocialMemoryLab/hippConn (dataset-specific wrappers).

## Author contributions

I.F.: conceptualization, formal analysis, software, visualization, writing – original draft preparation, writing – review and editing. B.D.: conceptualization, data curation, formal analysis, funding acquisition, investigation, software, supervision, visualization, writing – original draft preparation, writing – review and editing.

## Acknowlegements

This project was supported by grants from the Louisiana Board of Regents (LEQSF[2024-27]-RD-A-25 to B.D.) and National Science Foundation (2615253 to B.D.).

