## Supplementary Information for "Functional organization of social cognition and language in the human hippocampus"

### **Figure S1**. Contrast value (expressed in % signal change) within each hippocampal ROI at a range of ROI sizes. Contrast is sentences versus nonwords (language-preferring ROI), people versus places (semantic task; person-preferring ROI), and places versus people (semantic task; place-preferring ROI). Responses are extracted in data independent of those used to define the ROI.

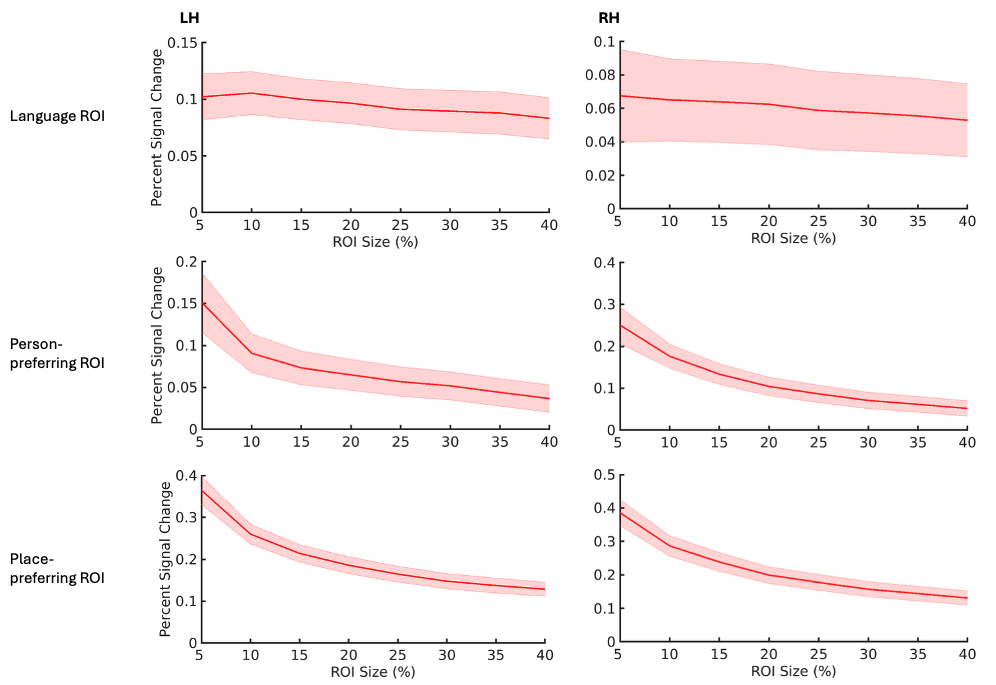

**Figure S2**. Seed-based resting-state correlation maps from individual participants P1 – P5 for language-, person-, and place-preferring ROIs.

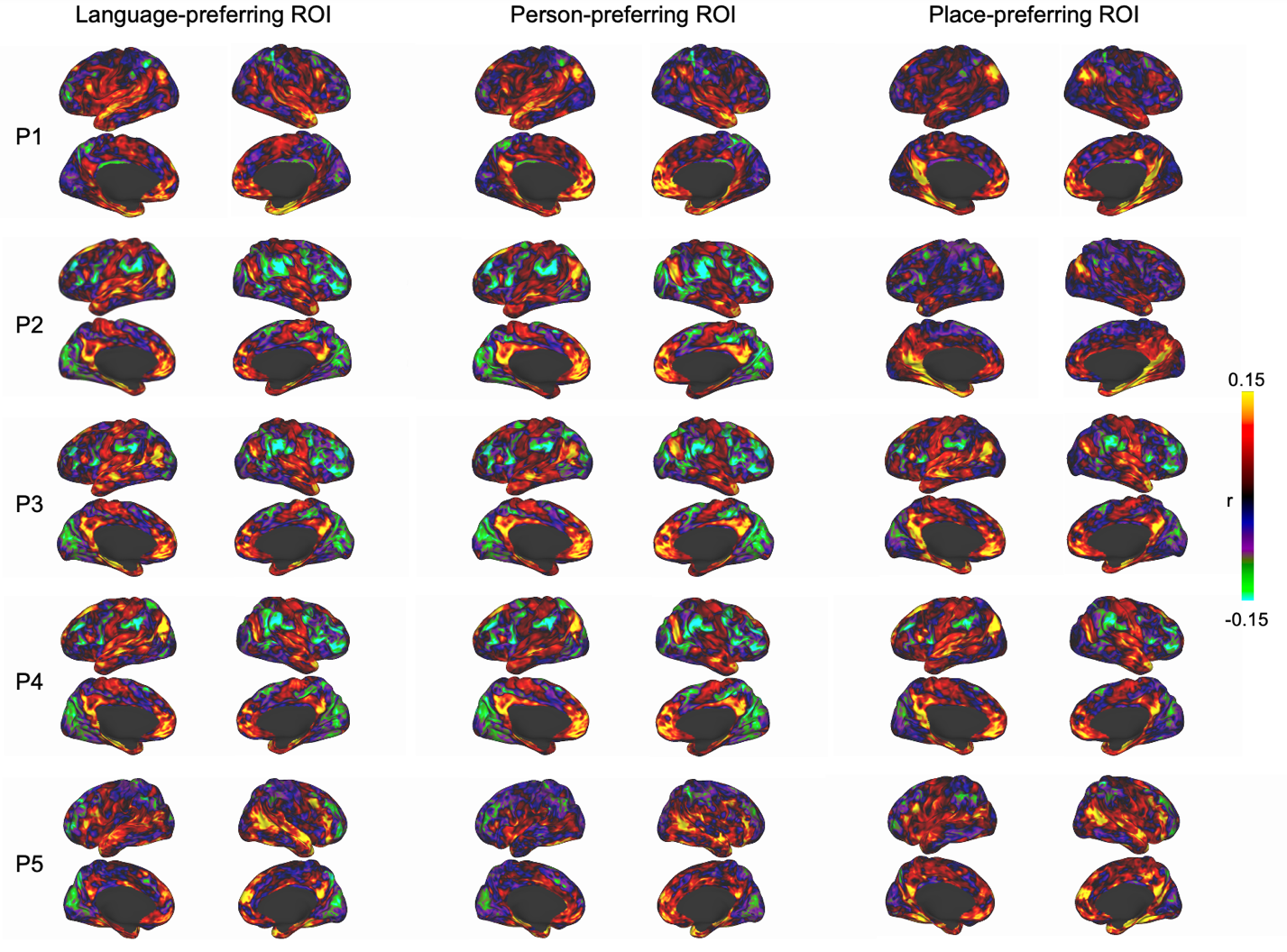

**Figure S3**. Seed-based resting-state correlation maps from individual participants P6 – P10 for language-, person-, and place-preferring ROIs.

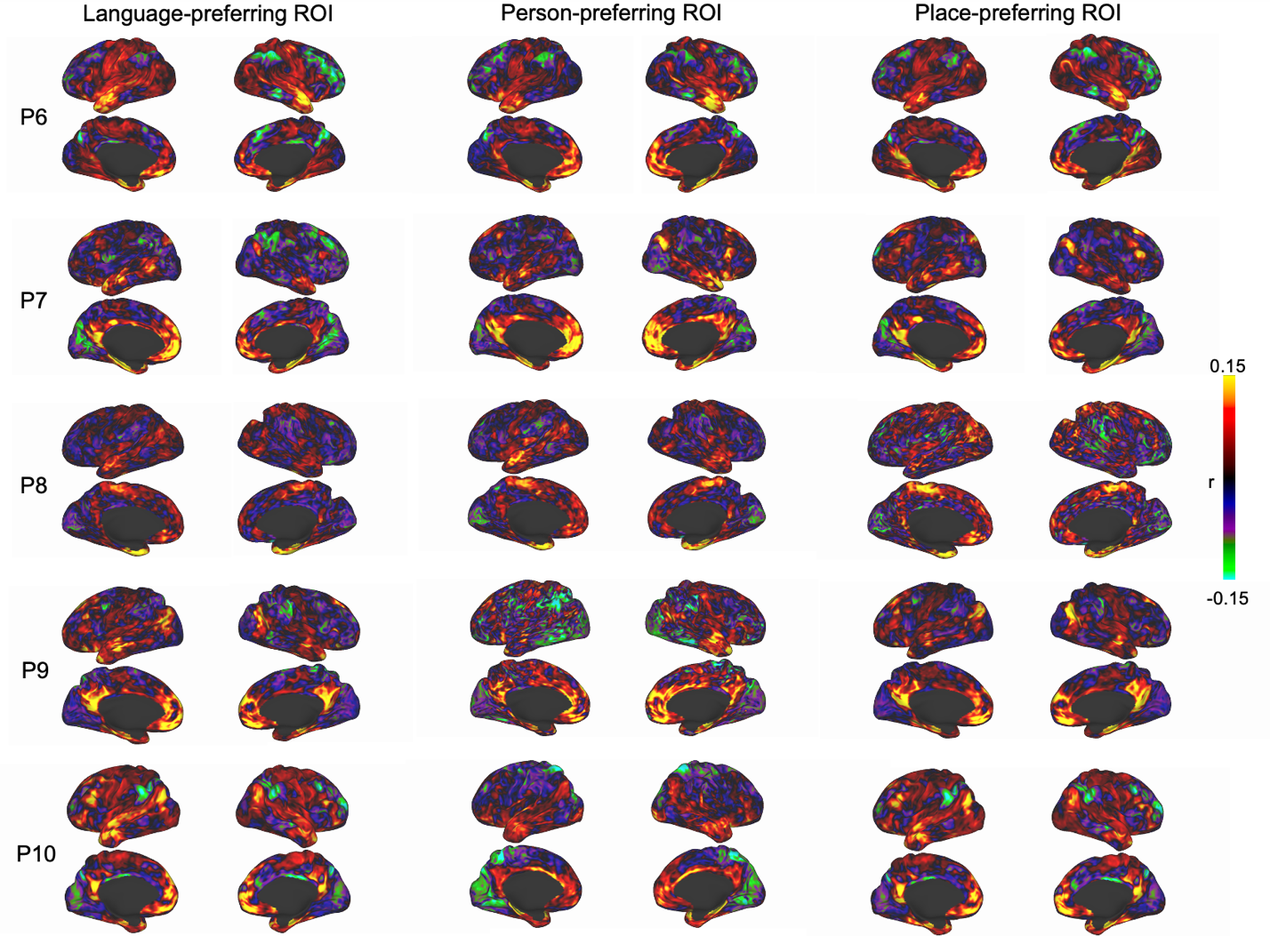

### **Table S1.** Full statistics from the region-of-interest analysis: pairwise comparisons of conditions. Linear mixed effects model across runs, with a random intercept for participant.

Language-preferring ROI

| **Task contrast** | **Left hippocampus** |  | **Right hippocampus** |  |
| --- | --- | --- | --- | --- |
|  | ***t*** | ***P*** | ***t*** | ***P*** |
| Person vs Place (visual) | -0.12 | 0.55 | -1.33 | 0.91 |
| Person vs Object (visual) | 2.90 | 2.78E-03 | 5.06 | 3.15E-06 |
| Familiar vs Unfamiliar Person (visual) | 2.45 | 8.93E-03 | 1.72 | 0.045 |
| Person vs Place (semantic) | -2.04 | 0.98 | -2.23 | 0.98 |
| Person vs Object (semantic) | 5.38 | 1.05E-06 | 4.28 | 4.30E-05 |
| Person vs Place (episodic) | -2.78 | 1.00 | -3.52 | 1.00 |
| Person vs Object (episodic) | 4.33 | 3.71E-05 | 2.73 | 4.38E-03 |
| Person vs Place (dynamic) | -1.38 | 0.91 | -1.31 | 0.90 |
| Person vs Object (dynamic) | 1.66 | 0.051 | 2.64 | 5.24E-03 |
| Place vs Person (visual) | 0.12 | 0.45 | 1.33 | 0.095 |
| Place vs Object (visual) | 2.20 | 0.016 | 8.52 | 1.53E-11 |
| Familiar vs Unfamiliar Place (visual) | 3.08 | 1.69E-03 | 1.76 | 0.043 |
| Place vs Person (semantic) | 2.04 | 0.023 | 2.23 | 0.015 |
| Place vs Object (semantic) | 3.79 | 2.07E-04 | 5.26 | 1.58E-06 |
| Place vs Person (episodic) | 2.78 | 3.88E-03 | 3.52 | 4.66E-04 |
| Place vs Object (episodic) | 4.11 | 7.52E-05 | 5.35 | 1.17E-06 |
| Place vs Person (dynamic) | 1.38 | 0.087 | 1.31 | 0.097 |
| Place vs Object (dynamic) | 2.96 | 2.21E-03 | 3.82 | 1.59E-04 |
| Belief vs Photo | 1.24 | 0.11 | 0.64 | 0.26 |
| Sentences vs Nonwords | 3.77 | 2.70E-04 | 1.58 | 0.061 |

Person-preferring ROI

| **Task contrast** | **Left hippocampus** |  | **Right hippocampus** |  |
| --- | --- | --- | --- | --- |
|  | ***t*** | ***P*** | ***t*** | ***P*** |
| Person vs Place (visual) | 3.58 | 3.93E-04 | 3.64 | 3.29E-04 |
| Person vs Object (visual) | 5.22 | 1.78E-06 | 3.69 | 2.78E-04 |
| Familiar vs Unfamiliar Person (visual) | 2.95 | 2.46E-03 | 3.52 | 4.65E-04 |
| Person vs Place (semantic) | 2.97 | 2.31E-03 | 3.25 | 1.04E-03 |
| Person vs Object (semantic) | 7.35 | 9.37E-10 | 3.89 | 1.53E-04 |
| Person vs Place (episodic) | 1.65 | 0.052 | 1.12 | 0.13 |
| Person vs Object (episodic) | 3.63 | 3.36E-04 | 2.53 | 7.40E-03 |
| Person vs Place (dynamic) | 1.70 | 0.047 | 2.40 | 9.69E-03 |
| Person vs Object (dynamic) | 3.16 | 1.24E-03 | 3.43 | 5.56E-04 |
| Belief vs Photo | 0.87 | 0.19 | 0.86 | 0.20 |
| Sentences vs Nonwords | 2.05 | 0.024 | 1.15 | 0.13 |

Place-preferring ROI

| **Task contrast** | **Left**  **hippocampus** |  | **Right hippocampus** |  |
| --- | --- | --- | --- | --- |
|  | ***t*** | ***P*** | ***t*** | ***P*** |
| Place vs Person (visual) | 8.61 | 1.12E-11 | 5.18 | 2.05E-06 |
| Place vs Object (visual) | 5.29 | 1.41E-06 | 7.72 | 2.53E-10 |
| Familiar vs Unfamiliar Place (visual) | 3.90 | 1.49E-04 | 3.63 | 3.38E-04 |
| Place vs Person (semantic) | 6.28 | 4.35E-08 | 5.64 | 4.12E-07 |
| Place vs Object (semantic) | 8.29 | 3.40E-11 | 7.95 | 1.13E-10 |
| Place vs Person (episodic) | 6.31 | 3.89E-08 | 6.99 | 3.41E-09 |
| Place vs Object (episodic) | 5.74 | 2.92E-07 | 7.63 | 3.59E-10 |
| Place vs Person (dynamic) | 5.56 | 3.40E-07 | 4.35 | 2.70E-05 |
| Place vs Object (dynamic) | 4.09 | 6.71E-05 | 4.57 | 1.28E-05 |
| Belief vs Photo | 1.28 | 0.10 | 0.50 | 0.31 |
| Sentences vs Nonwords | 3.79 | 2.58E-04 | 2.91 | 2.97E-03 |

### **Table S2.** Full statistics for the analysis of functional connectivity between hippocampal regions-of-interest (ROIs; language-preferring, person-preferring, and place-preferring) and cortical networks (default network-B, DN-B; default network-A, DN-A; and language network, LN). Post-hoc tests comparing functional connectivity across networks for a given hippocampal ROI. Linear mixed effects model, with a random intercept for participant.

Language-preferring ROI

| **Network 1** | **Network 2** | ***t*** | ***P*** |
| --- | --- | --- | --- |
| DN-B | LN | 1.45 | 0.15 |
| DN-A | LN | 0.94 | 0.35 |
| DN-A | DN-B | -0.51 | 0.61 |

Person-preferring ROI

| **Network 1** | **Network 2** | ***t*** | ***P*** |
| --- | --- | --- | --- |
| DN-B | LN | 3.10 | 2.26E-03 |
| DN-A | LN | 0.75 | 0.46 |
| DN-A | DN-B | -2.36 | 0.02 |

Place-preferring ROI

| **Network 1** | **Network 2** | ***t*** | ***P*** |
| --- | --- | --- | --- |
| DN-B | LN | 3.19 | 1.73E-03 |
| DN-A | LN | 5.56 | 1.11E-07 |
| DN-A | DN-B | 2.37 | 0.02 |
